# Dissecting the role of Not5 in regulating cytoplasmic mRNA decay

**DOI:** 10.64898/2026.12.24.776618

**Authors:** Lana N. Christensen, Sophie Martin, Hope Eden, Austin Sponaugle, Winston Timp, Jeff Coller

**Affiliations:** Department of Molecular Biology and Genetics, Johns Hopkins University, Baltimore, MD, USA; Department of Biomedical Engineering, Johns Hopkins University, Baltimore, MD, USA

## Abstract

The Ccr4-Not complex monitors ribosomes to trigger codon optimality-dependent mRNA decay by binding the ribosomal E-site via the N-terminal domain of Not5p. However, Not5p’s contribution to the individual steps of the mRNA decay pathway remains unclear. Here, we use transcriptome-wide nanopore RNA sequencing to measure poly(A) tail lengths and mRNA abundance at steady state and following transcription shutoff. At steady state, *not5*Δ yeast exhibit shorter poly(A) tails than wild-type, resembling the decapping mutant *dcp2*Δ rather than the deadenylase mutants *ccr4*Δ and *caf1*Δ. In line with this, *not5*Δ yeast exhibit slower poly(A) tail shortening following transcription shutoff at 37°C. Deletion of the Not5p N-terminal domain alone does not reproduce the alterations in steady-state poly(A) tail lengths or codon optimality-dependent changes in mRNA abundance observed in *not5*Δ yeast. Using reporter decay assays and polysome profiling, we further identify distinct phenotypes associated with these two mutants. Together, our results support a role for Not5p in regulating the transition from deadenylation to decapping and highlight the importance of distinguishing the ribosome-associated functions of Not5p from its broader role in maintaining Ccr4-Not complex integrity.

## Introduction

The majority of cytoplasmic mRNA is degraded co-translationally by an assembly of decay factors which recognize translation rate and trigger decay accordingly. The biochemical pathway of this process has been determined to occur in a stepwise manner beginning first with deadenylation of the 3’ polyadenosine (poly(A)) tail by the Pan2p/Pan3p complex and the Ccr4p and Caf1p deadenylases, followed by removal of the 5’-7-methylguanosine cap by the enzyme Dcp2p, and ending with exonucleolytic decay of the body of the message by Xrn1p, which predominantly occurs in the 5’-3’ direction following the last translating ribosome (Dowdle & Lykke-Andersen, 2025; Hu et al., 2009; Muhlrad et al., 1994; Pelechano et al., 2015). Although we understand the steps in which canonical cytoplasmic mRNA decay occurs, we do not yet fully understand how mRNA decay factors assemble onto translating ribosomes, recognize translation rate, and result in the wide array of mRNA half-lives across the transcriptome.

A major arbiter of co-translational mRNA decay is the Ccr4-Not complex, which plays a role in post-transcriptional control of gene expression globally. The Ccr4-Not complex is a large multi-subunit complex conserved across eukaryotes which contains 9 core subunits in yeast: Not1-5p, Caf1p, Ccr4p, Caf40p, and Caf130p (in humans 8 core subunits: CNOT1-3, CNOT7/8, CNOT6/6L, CNOT9, and CNOT10/11; CNOT4 interacts but is not stably bound) (Caulier et al., 2025; Collart & Panasenko, 2017). This complex is known as the major deadenylase complex due to the deadenylase enzymes Caf1p and Ccr4p, which are stably bound and regulate co-translational mRNA decay. Indeed, recent work has shown that the Ccr4-Not complex can monitor and bind translating ribosomes via the N-terminal domain of the Not5p module not only in yeast but in humans, placing the Ccr4-Not complex, and more importantly, Not5p, at the forefront of mRNA decay (Absmeier et al., 2023; Buschauer et al., 2020; Zhu et al., 2024).

Not5p was found to bind the ribosomal E-site in a conformation in which both the A-site and E-site lack a tRNA, indicative of a slow translational state. The rate of translation elongation is a major determinant of transcript stability through a process termed codon optimality-mediated mRNA decay (Bae & Coller, 2022; Hanson et al., 2018; Presnyak et al., 2015). Not5p’s preferential binding to slowly translating ribosomes is thought to promote recruitment of the Ccr4-Not complex, thus, initiating the cascade of events necessary for mRNA decay in a codon optimality-dependent manner (Buschauer et al., 2020). Previous work showed that both complete loss of Not5p and deletion of its N-terminal domain stabilized non-optimal mRNA reporters, disrupting the relationship between codon optimality and mRNA stability (Buschauer et al., 2020).

However, it remains unclear which step of the mRNA decay pathway is impaired in these mutants. The proposed model predicts that loss of Not5p-mediated ribosome binding would impair deadenylation by reducing the recruitment of the major cytoplasmic deadenylases, Ccr4p and Caf1p. Previous studies have implicated Not5p in regulating deadenylation through pulse-chase northern blot analysis of the MFA2 transcript (Tucker et al., 2002). However, Not5p has also been implicated in regulating decapping, as loss of Not5p leads to the stabilization of MFA2 as a deadenylated but capped species, as well the stabilization of EDC1, a transcript known to undergo deadenylation-independent decapping (Alhusaini & Coller, 2016; Muhlrad & Parker, 2005). Despite this, the extent to which Not5p regulates deadenylation globally remains unclear. Furthermore, whether Not5p is necessary for the recruitment of the remaining Ccr4-Not complex subunits to translating ribosomes has not been established.

To address this, we use transcriptome-wide nanopore RNA sequencing to examine the contribution of Not5p to steady-state poly(A) tail lengths and deadenylation following transcription shutoff. We complement these analyses by directly measuring mRNA decay and deadenylation rates using codon optimality reporters. Lastly, we use polysome profiling to investigate the contribution of Not5p to the recruitment of Ccr4-Not complex subunits to translating ribosomes. Our findings reveal that loss of Not5p leads to the accumulation of short-tailed transcripts at steady-state and impairs poly(A) tail removal in a codon optimality-dependent manner. The deletion of the Not5p N-terminal domain alone alters polysome association of the major cytoplasmic deadenylases without reproducing the steady-state poly(A) tail phenotypes observed upon the complete loss of Not5p. Moreover, expression of Not5p lacking its N-terminal domain restores the abundance of several Ccr4-Not complex subunits and rescues several phenotypes associated with complete loss of Not5p. Taken together, these observations suggest that several mRNA decay phenotypes associated with loss of Not5p may reflect its broader role in maintaining Ccr4-Not complex integrity rather than its established ribosome-binding function.

## Results

### Loss of Not5p alters steady-state mRNA levels and poly(A) tail lengths

To determine how Not5p affects poly(A) tail shortening, we performed nanopore RNA sequencing on steady-state RNA in both *not5*Δ and *not5-NTD*Δ yeast. As controls, we performed parallel nanopore RNA sequencing on yeast mutated for the major decapping enzyme, *dcp2*Δ, as well as the major deadenylases that Not5p is thought to regulate*, caf1*Δ and *ccr4Δ. Not5*Δ yeast showed a significantly shorter global median poly(A) tail length per gene relative to wild-type, 28A and 32A, respectively, whereas *not5-NTD*Δ global median poly(A) tail length per gene showed no significant difference from wild-type (Fig. 1A). This result indicated that the loss of Not5p leads to globally shorter poly(A) tails at steady state, which was not dependent on the N-terminal domain known for its physical contact with the ribosome and recruiting the Ccr4-Not complex (Buschauer et al., 2020).

**Figure 1.**
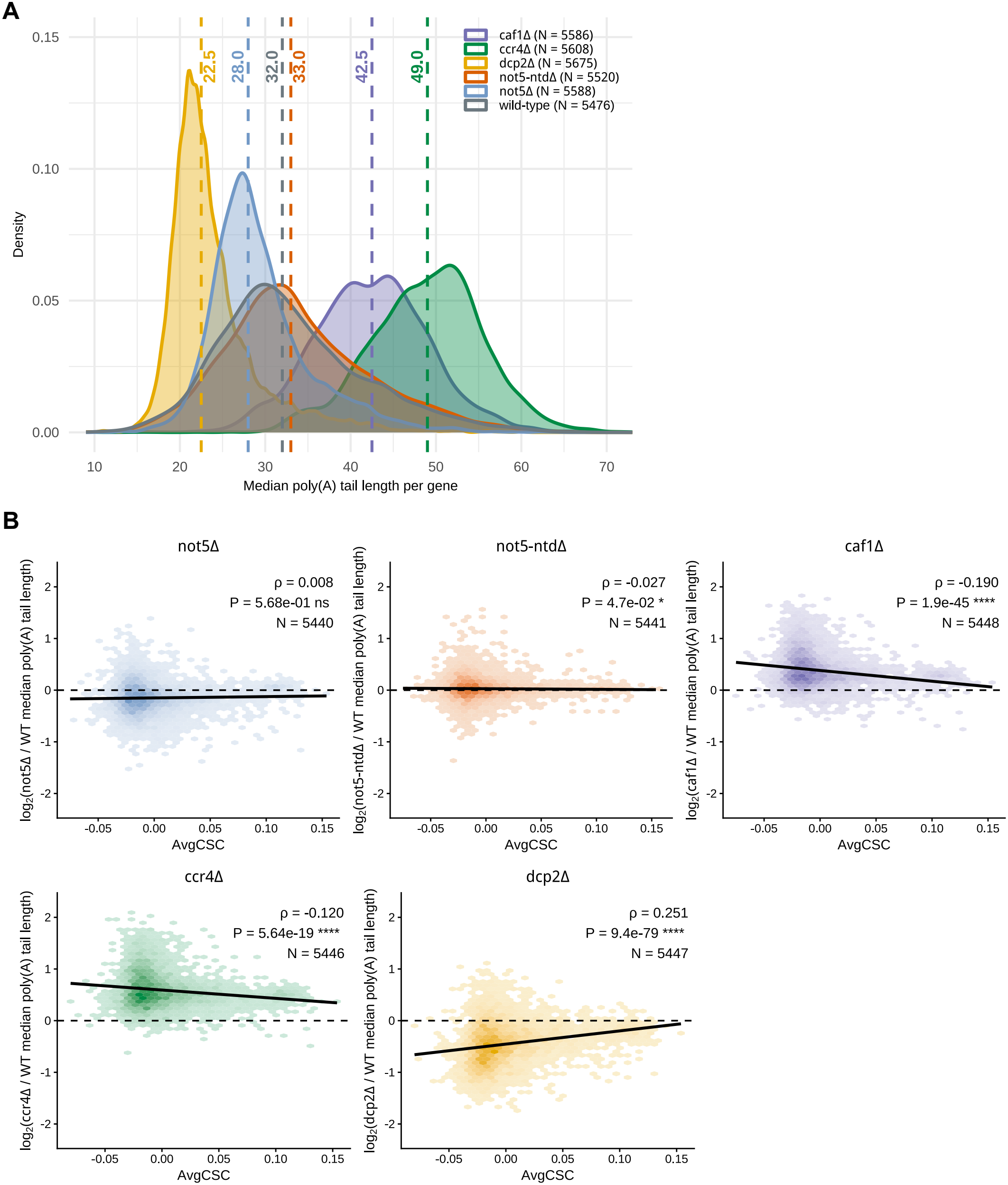
Gene-level analysis of steady-state poly(A) tail lengths in yeast mRNA decay mutants. **A.** Distribution of median poly(A) tail length per gene averaged across three biological replicates per genotype in wild-type, *not5Δ, not5-NTDΔ, dcp2Δ, ccr4*Δ, and *caf1*Δ yeast. Global median poly(A) tail lengths were calculated independently for each biological replicate (n=3 per genotype). Statistical significance relative to wild-type was determined using two-sided Welch’s t-tests with Benjamini-Hochberg correction for multiple comparisons. Adjusted P-values: *not5*Δ P = 0.00236; *not5-NTD*Δ P = 0.113; *caf1*Δ P = 0.000422; *ccr4*Δ P = 0.00236; *dcp2*Δ P = 0.000422. N = number of genes per genotype making up the global per gene poly(A) tail distribution **B.** Ratio of median poly(A) tail length per gene between mutant and wild-type correlated with Average CSC using Spearman correlation.

*Dcp2*Δ yeast had a significantly shorter global median poly(A) tail length per gene relative to wild-type, 22.5A and 32A, respectively, even shorter than that of *not5*Δ and reminiscent of mRNAs accumulating as deadenylated capped species. *Ccr4*Δ and *caf1*Δ yeast had longer global median poly(A) tail lengths per gene relative to wild-type at steady state, 49A and 42.5A, respectively, indicative of a global poly(A) tail shortening defect. Importantly, these control strains corroborated previous results which showed the same trends (Czarnocka-Cieciura et al., 2024). Overall, the loss of Not5p did not show the poly(A) tail shortening defect expected by the loss of the co-translational recruitment of the major deadenylases, as is seen by the *caf1*Δ and *ccr4*Δ poly(A) tail distributions at steady state.

mRNA stability and translation are coupled at the ribosome, with non-optimal codons leading to slow translation rate and rapid mRNA decay. Therefore, to determine if the global changes in poly(A) tail lengths per gene in our nanopore sequencing data were due to co-translational decay effects, we used a metric that weighs the impact of codons on decay, the codon stabilization coefficient (CSC), and calculated an average CSC per gene (AvgCSC) (Presnyak et al., 2015). At steady state, changes in poly(A) tail length per gene in *not5*Δ relative to wild-type had no correlation with AvgCSC globally, indicating a decrease in median poly(A) tail length for mRNA that is largely independent of codon optimality. Similarly, *not5-NTD*Δ changes in poly(A) tail length per gene relative to wild-type had a weak correlation with AvgCSC (Fig. 1B). *Dcp2*Δ yeast poly(A) tail lengths per gene relative to wild-type showed a global positive correlation with AvgCSC, indicating that the loss of the major decapping enzyme has a greater effect on the steady-state poly(A) tail lengths of non-optimal mRNAs relative to optimal, likely because the steady-state poly(A) tail lengths of optimal mRNAs are already quite short relative to non-optimal (Audebert et al., 2024; Czarnocka-Cieciura et al., 2024; Subtelny et al., 2014). Poly(A) tail length per gene relative to wild-type in *ccr4*Δ and *caf1*Δ yeast showed a negative correlation with AvgCSC, indicating the major Ccr4-Not deadenylases have a greater effect on shortening the poly(A) tail lengths of non-optimal mRNAs than optimal (Fig. 1B).

In *caf1*Δ and *ccr4*Δ yeast, changes in mRNA levels at steady state relative to wild-type had negative correlations with AvgCSC. Non-optimal transcripts tended to increase, and optimal transcripts tended to decrease relative to wild-type (Supp. Fig. 1A). This suggested the preferential effect of these deadenylases on the poly(A) tails of non-optimal mRNAs may contribute to their increased levels at steady state. *Dcp2*Δ yeast also had a strong negative correlation between changes in mRNA levels at steady state and AvgCSC (Supp. Fig. 1A). Since the loss of Dcp2p decreased the average poly(A) tail length per gene of non-optimal mRNAs more than optimal at steady state, *dcp2*Δ yeast likewise showed a greater increase in non-optimal mRNA levels at steady state relative to wild-type yeast.

In contrast to the relationship observed between poly(A) tail length and AvgCSC, changes in mRNA levels in *not5*Δ yeast exhibited a strong negative correlation with AvgCSC (Supp. Fig. 1A). Specifically, non-optimal transcripts tended to increase whereas optimal transcripts tended to decrease in abundance relative to wild-type. Furthermore, the changes in global mRNA levels at steady state in *not5-NTD*Δ yeast did not correlate with AvgCSC, indicating the *not5*Δ effect on mRNA levels at steady state is not due to the N-terminal domain that contacts the ribosome (Supp. Fig. 1A). Overall, we observed a disconnect between the effects of the loss of Not5p relative to the loss of the N-terminal domain alone on poly(A) tail lengths and mRNA levels at steady state.

### Loss of Not5p alters mRNA half-lives globally

Although *not5*Δ yeast exhibit shorter poly(A) tails at steady state, this does not preclude a defect in deadenylation rate over time. To investigate this possibility, we performed global transcription shutoff using the temperature-sensitive RNA Pol II strain *rpb1-1,* shifted to 37°C, combined with nanopore RNA sequencing to measure mRNA decay and deadenylation rates in wild-type and *not5*Δ yeast over time (Fig. 2A) (Nonet et al., 1987; Presnyak et al., 2015). Transcription shutoff was confirmed in both wild-type and *not5*Δ samples (Supp. Fig. 2, 4, 7C). mRNA half-lives spanned a wide range in wild-type, with a median half-life of 6.3 minutes (Fig. 2B). Importantly, our wild-type half-life data correlated well with previously published mRNA half-life datasets in yeast (Supp. Fig. 3B). mRNA half-lives were more widely dispersed in *not5*Δ yeast, with a median half-life of 16 minutes, suggesting a decline in the rate of mRNA decay in *not5*Δ relative to wild-type (Fig. 2C). Because the time course ends at 30 minutes, half-lives longer than 30 minutes are extrapolated. Genes with negative fitted decay rates, which were most common in *not5*Δ, were excluded from these distributions (see Methods), so the *not5*Δ median underestimates the extent of stabilization.

**Figure 2.**
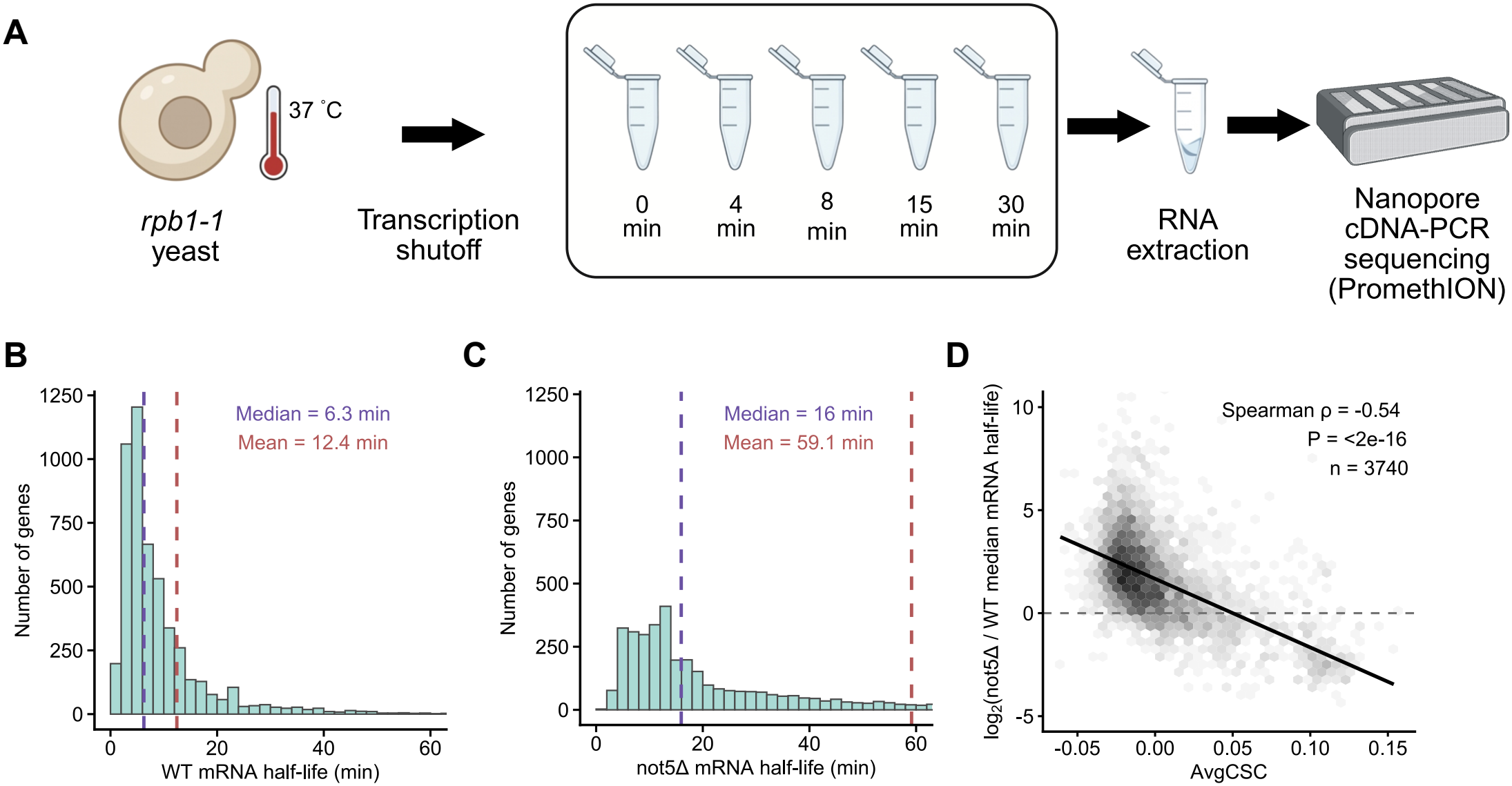
Transcriptome-wide analysis of mRNA decay following transcription shutoff in yeast. **A.** Schematic of experimental design: *rpb1-1* yeast were grown at the permissive temperature of 24°C, then shifted to the non-permissive temperature of 37°C which leads to the loss of function of Rpb1, resulting in transcription shutdown. Samples were collected over a time course in triplicate per genotype. RNA was extracted and libraries prepped using the Oxford Nanopore Technologies cDNA-PCR Sequencing V14-Barcoding kit (SQK-PCB114.24). Barcoded samples were multiplexed and sequenced on PromethION flow cells (*BioRender*, 2026). **B.** Histogram of wild-type, *rpb1-1* yeast transcriptome-wide mRNA half-lives. Mean hl: 12.4 minutes; median hl: 6.3 minutes. Red dashed line, mean; purple dashed line, median. Y-axis represents the median mRNA half-life across the 2-3 replicates per gene after filtering **C.** Histogram of *not5*Δ, *rpb1-1* yeast transcriptome-wide mRNA half-lives. Mean hl: 59.1 minutes; median hl: 16 minutes. Plot cutoff at 60 minutes for visual purposes but half-lives span further out for *not5*Δ. Half-lives longer than the 30-minute time course are extrapolated. **D.** Correlation of the log2 Fold Change in mRNA half-lives between *not5*Δ, *rpb1-1* and wild-type, *rpb1-1* yeast with AvgCSC (Spearman rho = −0.54, p < 2e-16, N = 3741).

To determine if changes in the rate of mRNA decay could explain the steady-state mRNA abundance changes seen in *not5*Δ yeast (Supp. Fig. 1A), we correlated the changes in mRNA half-lives relative to wild-type with AvgCSC. Consistent with our steady-state mRNA abundance measurements, changes in mRNA half-lives exhibited a strong negative correlation with AvgCSC (Fig. 2D, Spearman rho = −0.54, p < 2e-16).

Specifically, non-optimal mRNAs showed the largest increase in half-life in *not5*Δ relative to wild-type, whereas optimal mRNAs showed little change or a relative decrease in half-life. Together, these findings suggest that transcriptome-wide alterations in codon optimality-mediated mRNA decay contribute to the changes in steady-state mRNA abundance observed in *not5*Δ yeast.

### Loss of Not5p globally slows deadenylation rate at 37°C

To determine if Not5p affects deadenylation rate, we calculated global deadenylation rates per gene in wild-type and *not5*Δ yeast using our transcription shutoff and nanopore RNA sequencing dataset, which measured poly(A) tails over time across the entire transcriptome. In wild-type yeast, we observed robust deadenylation over time, with transcripts exhibiting higher AvgCSC values undergoing a slower reduction in poly(A) tail length than those with lower AvgCSC (Supp. Fig. 5A-D, 7A). In *not5*Δ yeast, we saw the opposite of this effect, with a global stabilization or increase in median tail lengths over time, and a flip in the relationship between AvgCSC and poly(A) tail removal relative to wild-type, such that high AvgCSC transcripts appeared to shorten their poly(A) tails faster than low AvgCSC transcripts within the 0–4-minute window of decay (Supp. Fig. 6A-D). We calculated deadenylation rate per transcript globally in wild-type and *not5*Δ yeast by fitting the median poly(A) tail length per gene over time to exponential decay curves. Importantly, negative apparent poly(A) tail removal rate (k) values were kept in this dataset as opposed to the mRNA half-life dataset due to *not5*Δ having increasing, or moderately flat median poly(A) tail trajectories over time for a large number of transcripts. We additionally excluded timepoints on a per gene basis with a bootstrapped 95% confidence interval width greater that 20 for median poly(A) tail length to ensure that only timepoints with reliable tail-length estimates were included per gene. We saw that *not5*Δ yeast had a significant decline in apparent poly(A) tail-shortening rates relative to wild-type, with global median fitted rate constants of −0.003 min⁻¹ (approximately k = 0), and 0.077 min⁻¹, respectively (Fig. 3A). Because the median poly(A) tail length of a gene can rise when its short-tailed molecules are degraded first, a median-based rate near zero in *not5*Δ indicates that net tail shortening is largely absent, not that tails are being extended. Thus, although poly(A) tails are shorter at steady state in *not5*Δ yeast, which is more indicative of a decapping defect, loss of Not5p also strongly reduced poly(A) tail removal globally after the shift to 37°C, highlighting the importance of this factor in serving a potential dual function in the process of mRNA decay.

**Figure 3.**
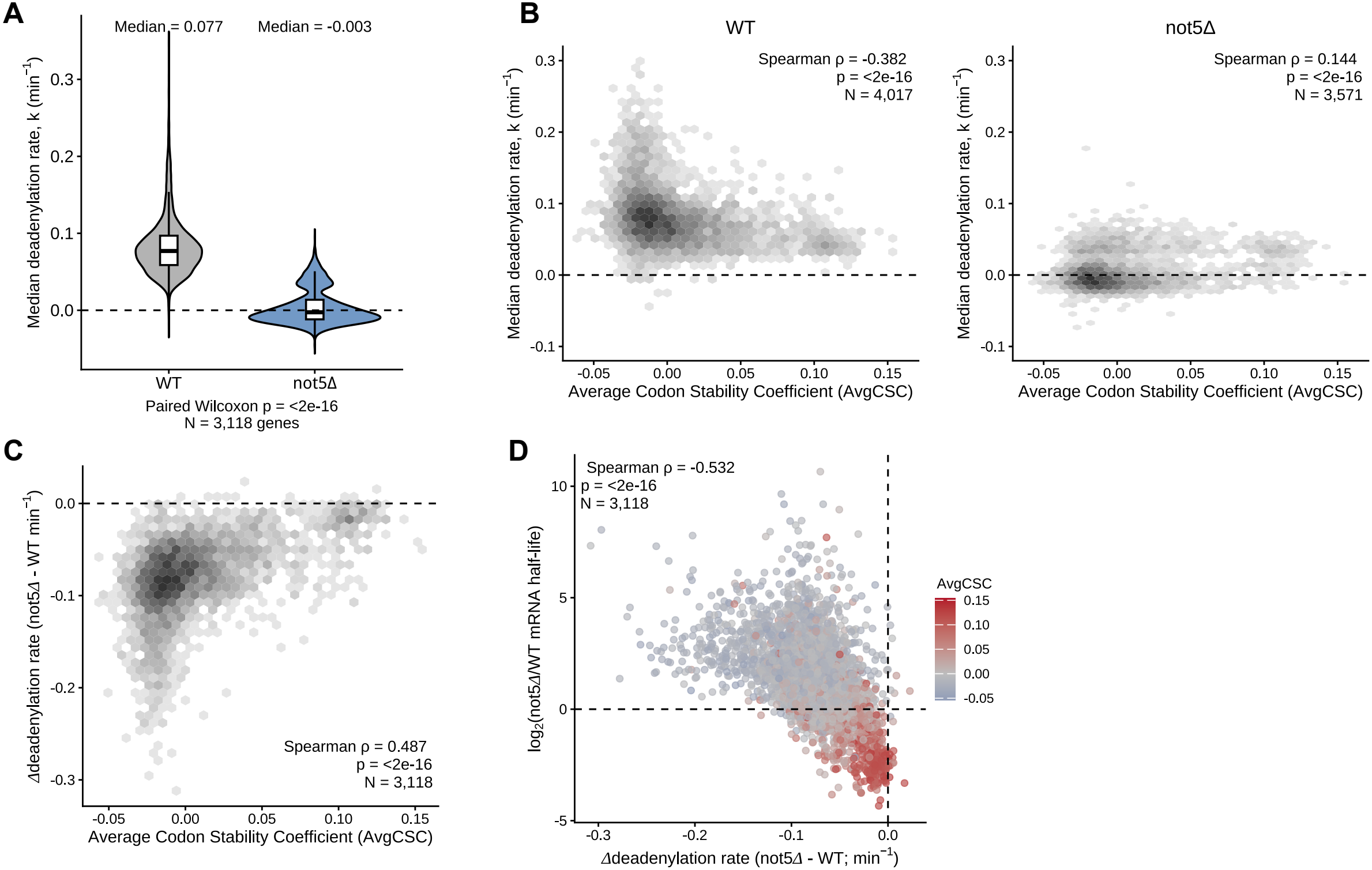
Transcriptome-wide analysis of deadenylation rates in yeast. **A.** Median deadenylation rate across N = 3,118 shared genes for *not5Δ, rpb1-1* (median = −0.003 min⁻¹) yeast and wild-type, *rpb1-1* yeast (median = 0.077 min⁻¹) (Paired Wilcoxon, p < 2e-16). **B.** Correlation of median deadenylation rate per gene in wild-type, *rpb1-1* yeast with AvgCSC (Spearman rho = −0.382, p < 2e-16, N = 4,017). Correlation of median deadenylation rate per gene in *not5Δ, rpb1-1* yeast with AvgCSC (Spearman rho = 0.144, p < 2e-16, N = 3,571). **C.** Correlation of the difference in deadenylation rate per gene between *not5*Δ and wild-type yeast with AvgCSC (Spearman rho = 0.487, p < 2e-16, N = 3,118). **D.** Correlation of the log2 Fold Change in mRNA half-life per gene in *not5Δ/*wild-type with the difference in deadenylation rate per gene between *not5*Δ and wild-type (Spearman rho = −0.532, p < 2e-16, N = 3,118). Each point is a gene; genes are colored by AvgCSC, with blue-grey being low AvgCSC (non-optimal) and red being high AvgCSC (optimal) transcripts.

We next sought to determine how deadenylation rate is affected by codon optimality, so we correlated global deadenylation rate with AvgCSC per transcript. In wild-type yeast, we saw a global negative correlation between deadenylation rate per transcript and AvgCSC, such that non-optimal transcripts deadenylated more rapidly than optimal (Fig. 3B, Spearman rho = −0.382, p < 2e-16, Supp. Fig. 7A), corroborating previous work which has shown this same pattern between deadenylation rate and codon optimality (Czarnocka-Cieciura et al., 2024; Presnyak et al., 2015). In *not5*Δ yeast, we saw a slightly positive correlation between deadenylation rate per transcript and AvgCSC, with a large decrease in the deadenylation rates of low AvgCSC transcripts (Fig.3B, Spearman rho = 0.144, p < 2e-16). The wild-type correlation depends on the window used for fitting and on which genes pass the filters, so we treat its direction, rather than its magnitude, as the robust result. When comparing the difference in *not5*Δ deadenylation rate per transcript with wild-type, *not5*Δ appeared to reduce the deadenylation rate of nearly all transcripts (Fig. 3C, Supp. Fig. 7B). However, because the deadenylation rate in *not5*Δ is close to zero for most transcripts, this difference is largely set by the wild-type rate, and its correlation with AvgCSC mainly restates the wild-type relationship in Fig. 3B. Although *not5*Δ seemed to affect non-optimal mRNA deadenylation rate more than optimal, this trend did not result in longer tails of non-optimal transcripts compared to optimal at steady state relative to wild-type. This suggests that alterations in the decapping stage of mRNA decay likely dominate the steady-state tail profile in *not5*Δ yeast.

Lastly, we sought to determine the global relationship between deadenylation rate and mRNA half-life changes between *not5*Δ and wild-type and how it trends with codon optimality. Thus, we looked at the correlation of mRNA half-life with differences in deadenylation rate per gene in *not5*Δ relative to wild-type, colored by AvgCSC per transcript. When comparing the ratio of mRNA half-life to the difference in deadenylation rate between *not5*Δ and wild-type, we saw a negative correlation. The transcripts that had increased mRNA half-life in *not5*Δ were predominantly low AvgCSC, and the transcripts with decreased half-life were predominantly high AvgCSC (Fig. 3D, Spearman rho = −0.532, p < 2e-16). Overall, the majority of transcripts appeared to have a slower poly(A) tail removal at some step in the decay process in *not5*Δ relative to wild-type.

### Loss of Not5p slows decay of a non-optimal reporter at 24°C

To directly test Not5p’s role in regulating codon-optimality-mediated deadenylation, we turned to reporter-based assays. We used synthetic (SYN) reporters driven by the same Gal-inducible promoter, encoding the same 60-amino acid protein with identical 5’ and 3’UTRs, and differing only in synonymous codon usage such that one is optimal (SYN-OPT) and one is non-optimal (SYN-NON-OPT) (Fig. 4A) (Presnyak et al., 2015). We performed transcription shutoff of these reporters by switching from galactose to glucose and collected yeast samples over time as the reporters decayed from steady state, followed by polyacrylamide northern blot analysis to observe decay over time.

**Figure 4.**
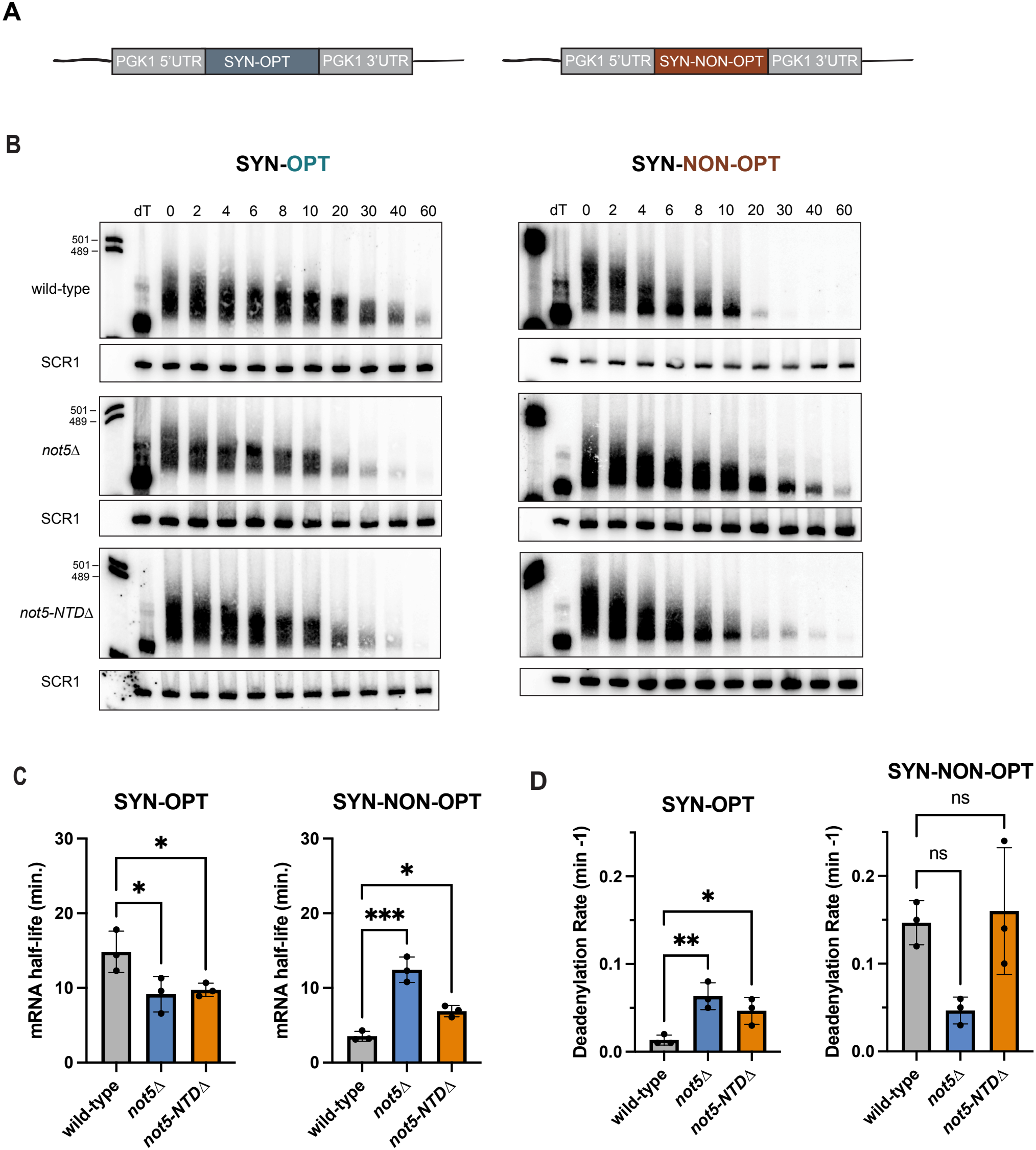
Reporter-based analysis of codon optimality-mediated mRNA decay in Not5 mutants. **A.** Schematic for SYN optimal (blue) and non-optimal (red) reporters. Originally designed for use in (Presnyak et al., 2015). **B.** Galactose-induced expression of SYN-optimal and SYN-non-optimal reporters was shut-off using Glucose repression in wild-type, *not5*Δ, and *not5-NTD*Δ yeast over time. RNA from these samples was run on 6% Urea-PAGE followed by northern blot analysis labeled using a radioactive probe against the poly-G tract in the 3’UTR shared across reporters. (dT = oligo dT hybridized/RNaseH digested WT RNA, representative of mRNA without poly(A) tail control sample) **C.** mRNA half-life per SYN reporter was determined for wild-type (grey), *not5*Δ (blue), and *not5-NTD*Δ (orange) by measuring total pixel intensity per lane, background subtracted, normalized to timepoint 0, and calculated as a percent remaining over time. Values were linearly transformed and the slope was used to calculate half-life using a single exponential decay formula. The mean SYN-OPT half-life decreased from 14.83 min in wild-type to 9.17 min in *not5*Δ (38.2% reduction, adjusted p = 0.0115) and 9.73 min in *not5-NTD*Δ (34.4% reduction, adjusted p = [update]). The mean SYN-NON-OPT half-life increased from 3.53 min in wild-type to 12.43 min in *not5*Δ (251.9% increase, adjusted p = 0.0080) and 6.90 min in *not5-NTD*Δ (95.3% increase, adjusted p = 0.0361). **D.** Deadenylation rates were determined for wild-type (grey), *not5*Δ (blue), and *not5-NTD*Δ (orange) yeast by measuring the median pixel migration distance across the length of each lane. The mean SYN-OPT apparent deadenylation rate constant increased from 0.0133 min⁻¹ in wild-type to 0.0633 min⁻¹ in *not5*Δ (375.0% increase, adjusted p = 0.0057) and 0.0467 min⁻¹ in *not5-NTD*Δ (250.0% increase, adjusted p = 0.0342). The mean SYN-NON-OPT apparent deadenylation rate constant decreased from 0.1467 min⁻¹ in wild-type to 0.0467 min⁻¹ in *not5*Δ (68.2% reduction, adjusted p = 0.0598) and increased to 0.1600 min⁻¹ in *not5-NTD*Δ (9.1% increase, adjusted p = 0.9101). Statistical significance was assessed for each panel using ordinary one-way ANOVA followed by Dunnett’s multiple comparisons test, with each mutant compared to wild-type (n = 3 biological replicates per genotype). Bars represent the mean, with error bars indicating the SD.

In wild-type, deadenylation rate and mRNA decay were faster on the non-optimal SYN reporter relative to the optimal SYN reporter, with average apparent deadenylation rate constants of 0.15 min⁻¹ and 0.01 min⁻¹ respectively (Fig. 4B, Supp. Fig. 8C-D). This confirmed that codon-optimality-dependent deadenylation rates play a strong role in the differences in half-life reported between the two reporters (Presnyak et al., 2015). In *not5*Δ yeast, the non-optimal reporter decayed slower than in wild-type, with an average deadenylation rate of 0.05 min⁻¹ and the optimal reporter appeared to deadenylate more rapidly than in wild-type, with an average deadenylation rate of 0.06 min⁻¹ (Fig. 4B-D).

Both of the optimal and non-optimal SYN reporter mRNA half-lives corresponded with the changes in deadenylation rate in *not5*Δ (Fig. 4C-D). Thus, in line with our global deadenylation sequencing results, *not5*Δ slows the poly(A) tail removal of the non-optimal reporter, leading to their increased stability. The faster apparent poly(A) tail removal of the SYN-OPT reporter in *not5*Δ differs from our global data, where loss of Not5p did not affect or relatively slowed deadenylation of optimal transcripts.

We also examined the deadenylation rate of the optimality reporters in *not5-NTD*Δ yeast because it is possible that the steady-state poly(A) tail distribution is not representative of deadenylation over time in this mutant. In *not5-NTD*Δ yeast, the non-optimal SYN reporter deadenylated similar to wild-type with an average deadenylation rate constant of 0.16 min⁻¹ and the optimal SYN reporter had a slightly faster deadenylation rate constant than wild-type of 0.05 min⁻¹. (Fig. 4D). Overall, the slowing of deadenylation rate for the SYN-NON-OPT reporter seen in the *not5*Δ yeast was relatively weakened in the *not5-NTD*Δ mutant, suggesting the decay defect in *not5*Δ yeast is not due to the N-terminal domain alone. In *not5-NTD*Δ yeast, we saw significant changes in mRNA half-life for both reporters, with a slight increase for the NON-OPT reporter and a slight decrease in half-life for the OPT reporter (Fig. 4C). In our steady-state nanopore sequencing of the *not5-NTD*Δ yeast, we saw no global effect on poly(A) tail length per gene in correlation with AvgCSC, and likewise we saw no correlation with steady-state changes in mRNA levels and AvgCSC in this mutant strain (Fig. 1). Overall, loss of the Not5p-NTD led to subtle changes in the decay of the SYN reporters relative to wild-type, however we do not see this effect recapitulated globally at steady state.

### Not5p is required for co-sedimentation of Caf1p and Ccr4p with polysomes

To gain a better understanding of the role Not5p plays in recruiting the Ccr4-Not complex to ribosomes (Buschauer et al., 2020), we performed polysome profiling followed by western blot analysis. We sequentially evaluated the polysome association of several Ccr4-Not complex subunits in wild-type, *not5*Δ, and *not5-NTD*Δ yeast. First, we confirmed previous observations that Not5p co-sediments with polysomes, and that Not5p-NTDΔ shifts into the free fraction, indicative of a loss in polysome association (Supp. Fig. 10A) (Buschauer et al., 2020). Then we sought to determine if loss of the Not5p contact to polysomes conferred loss of the Ccr4-Not complex to polysomes, as previously suggested. In wild-type, the major deadenylases, Caf1p and Ccr4p, and the major scaffold of the Ccr4-Not complex, Not1p, co-sedimented with polysome fractions (Fig. 5). In *not5*Δ and *not5-NTD*Δ yeast, Ccr4p, Caf1p and Not1p are shifted into the free fraction relative to wild-type; albeit Not1p to a lesser extent (Fig. 5). This suggested that Not5p, and more specifically, the Not5p N-terminal domain that binds the ribosome, plays a role in stabilizing the association of the Ccr4-Not complex to polysomes under the conditions tested.

**Figure 5.**
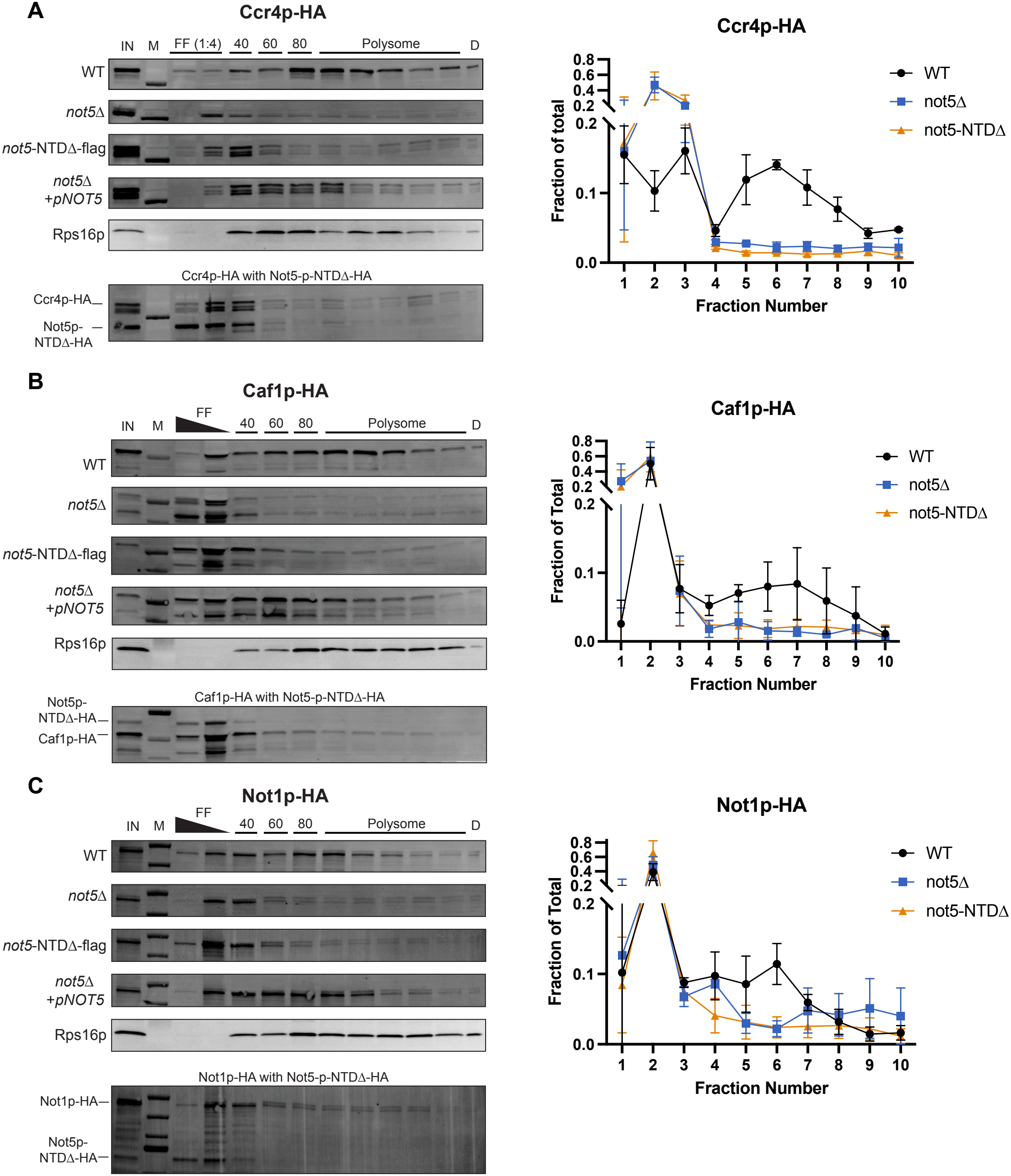
Polysome profiling of Ccr4-Not complex factors in Not5 mutants. **A.** Western blot analysis from polysome profiling of Ccr4p-HA in wild-type, *not5Δ, not5-NTDΔ-*flag, *not5*Δ +pNOT5, Rps16p ribosomal control, and *not5-NTDΔ-*HA with Ccr4p-HA on same blot. Quantification of Ccr4p-HA band intensity per fraction. **B.** Western blot analysis from polysome profiling of Caf1p-HA in wild-type, *not5Δ, not5-NTDΔ-*flag, *not5*Δ +pNOT5, Rps16p ribosomal control, and *not5-NTDΔ-*HA with Caf1-HA on same blot. Quantification of Caf1p-HA band intensity per fraction. **C.** Western blot analysis from polysome profiling of Not1p-HA in wild-type, *not5Δ, not5-NTDΔ-*flag, *not5*Δ +pNOT5, Rps16p ribosomal control, and *not5-NTDΔ-*HA with Not1p-HA on same blot. Quantification of Not1p-HA band intensity per fraction. Legend: IN = Input sample from total lysate, M = Marker protein ladder, FF = Free Fractions, FF 1:4 = Free fraction was diluted to 1:4 that of the remaining fractions, Black triangle represent FF1 diluted 1:8 and FF2 diluted 1:4 that of the remaining fractions. Diluted free fractions were accounted for in quantification graphs.

**Figure 6.**
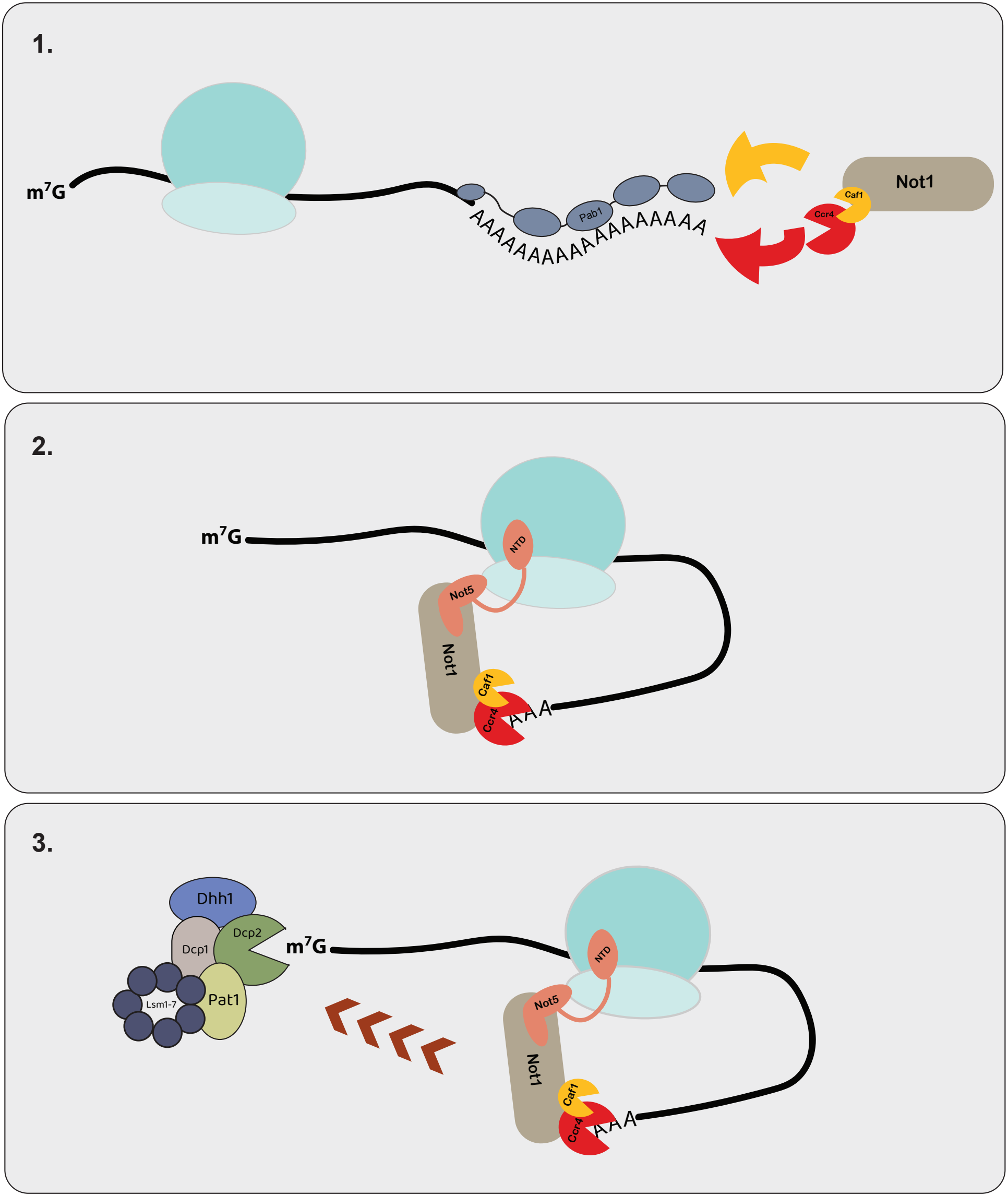
Model of Not5’s role in co-translational mRNA decay Step 1. Initiation of mRNA decay: deadenylation by Ccr4p and Caf1p to remove Pab1p (Webster et al., 2018). **Step 2.** Not5p binds the ribosome as a consequence of this deadenylation. **Step 3.** Removal of Poly(A) tail allows for communication from the Ccr4-Not complex to decapping factors leading to eventual decapping by Dcp2p. The removal of the Not5p-NTD alone is not sufficient to prevent codon-optimality-dependent deadenylation. Suggesting that deadenylation by Ccr4p and Caf1p occurs despite the loss of this Not5p interaction with ribosomes. Therefore, we propose a model in which an upstream event triggers the differential deadenylation rates of poly(A) tails, this leads to downstream binding of Not5p to the ribosome which may help recruit decapping associated factors, and eventually removal of poly(A) tails by deadenylation releases the 5’ cap to be decapped by Dcp2p. Loss of the entire Not5p disrupts the Ccr4-Not complex structurally, leading to the loss of Not2-4p, downregulation of Not1p and Ccr4p levels, as well as severe shifts of Ccr4p and Caf1p into the free fraction via polysome profiling. All of these observations support an explanation as to why loss of Not5 affects the transition from deadenylation to decapping. However, loss of the Not5p-NTD alone, restores many of these phenotypes to wild-type, suggesting Not5p-NTD binding to the ribosome is not what initiates codon optimality-dependent deadenylation.

Despite this observation, we noticed subtle differences in *not5*Δ yeast compared to *not5-NTD*Δ yeast in our polysome profiling analyses. Ccr4p was severely depleted, and the predominant protein band shifted to a lower molecular weight species specifically in *not5*Δ polysome profiling. On the other hand, the full-length size Ccr4p was rescued in *not5-NTD*Δ yeast but remained predominantly shifted in the free/40S fractions (Fig. 5A, Supp. Fig. 9B). Because total Ccr4p is reduced in *not5*Δ, its signal in the polysome fractions of this strain is close to background, and the fraction-of-total quantification for this strain should be read with that in mind. Furthermore, Caf1p co-sedimentation was slightly rescued in *not5-NTD*Δ yeast relative to *not5*Δ but still did not reach wild-type level polysome association, suggesting an intermediate phenotype (Fig. 5B, Supp. Fig. 9C). Lastly, Not1p co-sedimentation with polysomes was slightly retained in both *not5*Δ and *not5-NTD*Δ samples, albeit not to wild-type levels. In *not5-NTD*Δ yeast, Not1p had greater association with polysomes relative to the Not5p-NTDΔ band shift into the free fraction. Furthermore, the Not1p doublet, corresponding to the long and short form of Not1p, had a shift in the amount of the higher molecular weight band corresponding to Not1p-long in both *not5*Δ and *not5-NTD*Δ yeast (ratio approximately 1:1) relative to wild-type, which appeared to have a greater ratio of the low to high molecular weight band (ratio approximately 3:1) (Fig. 5C, Supp. Fig. 9A) (Pillet et al., 2022). This suggests regulation of Not1p is affected by Not5p in more ways than just recruitment to polysomes.

Polysome profiles for *not5*Δ yeast showed a reproducible decrease in the 80S peak, and subsequent increases in the 40S and 60S peaks, indicative of an 80S formation defect (Supp. Fig. 9D). Both 80S and the respective 40S and 60S peaks were rescued in *not5-NTD*Δ yeast. Overall, polysome profiling analyses of the Ccr4-Not complex elucidated several differences between *not5*Δ and *not5-NTD*Δ yeast which could explain some of the discrepancies in steady-state mRNA levels and steady-state poly(A) tail lengths per gene in these two Not5p mutants.

We further examined the differences between *not5*Δ and *not5-NTD*Δ that could help explain the global differences in mRNA profiles between these two mutants. To do this, we performed whole cell lysate western blot analysis in wild-type, *not5*Δ and *not5-NTD*Δ for the major Ccr4-Not complex subunits. We saw downregulation of several factors involved in the Ccr4-Not complex in *not5*Δ yeast, namely Not1p, Ccr4p, and strong depletion of Not2-4p, highlighting the important role Not5p is known to play in Ccr4-Not complex integrity (Supp. Fig. 10C) (Pillet et al., 2022; Russell et al., 2002).

Interestingly, we saw rescue of these factors to wild-type levels in *not5-NTD*Δ yeast, as has been previously shown in mouse embryonic fibroblast cells lacking the homologous CNOT3 N-terminal domain (Supp. Fig. 10C) (Suzuki et al., 2015). This suggests that some of the effects on mRNA decay in *not5*Δ may be due to the decreases in protein levels for several factors of the Ccr4-Not complex.

We next interrogated several decapping factors in the same whole cell lysate western blot analysis and did not see this same *not5Δ-*specific downregulatory effect on any of the factors tested (Supp. Fig. 10C). Interestingly, when we looked at polysome association of the decapping-associated factor Pat1p, we saw polysome co-sedimentation in wild-type yeast. However, upon the loss of Not5p, polysome co-sedimentation of Pat1p was lost, but free 80S co-sedimentation appeared to be maintained. In contrast, deletion of only the N-terminal domain of Not5p restored polysome co-sedimentation of Pat1p (Supp. Fig. 10B), implying that the body of the Not5p protein, including the Not-box domain which is necessary for interacting with Not2 and Not1, is sufficient to rescue expression of several mRNA decay factors (Bhaskar et al., 2013).

Overall, we do not see the same effect on total protein levels of the Ccr4-Not subunits in *not5-NTD*Δ yeast as we do upon complete loss of Not5p, suggesting that the differences in the mRNA profiles at steady state between these two mutant strains could be due to Not5p’s role in maintaining Ccr4-Not complex structural integrity rather than its contact with the ribosome. Indeed, the N-terminal domain of Not5p is required for wild-type polysome co-sedimentation of the major deadenylases, Ccr4p and Caf1p. However, we see no global effect on poly(A) tails at steady state in the *not5-NTD*Δ strain.

## Discussion

Previous work showed that Not5p binds to ribosomes via its N-terminal domain. It is thought that this interaction initiates mRNA decay, beginning with deadenylation. We sought to investigate the role of Not5p and its N-terminal domain in this regard. This study shows that the N-terminal domain of Not5p is required for co-sedimentation with polysomes of the major Ccr4-Not complex deadenylases, Caf1p and Ccr4p. However, the loss of polysome association of these deadenylases does not lead to the same global changes in poly(A) tail lengths as the loss of these enzymes completely at steady state. This is an unexpected result, as it is thought that Not5p directs these enzymes to elicit co-translational mRNA decay via its N-terminal domain binding to slow translating ribosomes. However, previous work has implicated Not5p in regulating mRNA decapping, thus shorter poly(A) tails at steady state upon the loss of Not5p is likely driven by a combination of defects in both steps of mRNA decay, or a transition-step between the two (Alhusaini & Coller, 2016; Buschauer et al., 2020). More interesting than this, however, is that Not5p without the N-terminal domain rescues average poly(A) tail lengths per gene at steady state and likewise rescues the codon optimality-dependent changes in mRNA levels at steady state that we see with a complete loss of Not5p. Together, these results suggest that loss of the Not5p N-terminal domain alone is not sufficient to explain the full spectrum of mRNA decay phenotypes in *not5*Δ yeast.

Loss of Not5p resulted in shorter poly(A) tail lengths at steady state, more similar to that of the *dcp2*Δ poly(A) tail length distribution, indicative of a decapping defect in this strain. Due to the implications of Not5p in regulating mRNA deadenylation and decapping from previous literature, we could not rule out the effects of Not5p’s role in deadenylation from simple steady-state poly(A) tail lengths, although the steady-state result is highly indicative of a later stage mRNA decay defect (Alhusaini & Coller, 2016; Muhlrad & Parker, 2005; Tucker et al., 2002). Thus, we measured global mRNA decay and deadenylation rates over time. Our findings were consistent with a role for Not5p in regulating codon optimality-mediated mRNA decay, as the dependence of mRNA decay on codon optimality seen in wild-type was largely lost in *not5*Δ, with non-optimal transcripts gaining the most stability. However, the potential effects of translation status of mRNA globally cannot be ruled out as a major source of mRNA stability and half-life changes in this strain given the evidence suggesting that *not5*Δ mutants have an initiation defect (Supp. Fig. 9D) (Allen et al., 2021). Furthermore, despite having shorter poly(A) tails overall at steady state, loss of Not5p also showed a global slowing of deadenylation rate for the entire transcriptome. Deadenylation rate was slowed more significantly for non-optimal transcripts, which could very well contribute to the increased levels of non-optimal mRNAs at steady state seen in *not5*Δ yeast. For optimal transcripts, the half-life and deadenylation comparisons were less consistent, with optimal transcripts degrading more rapidly in *not5*Δ yeast but deadenylating more slowly. We think the simplest explanation is that optimal mRNAs are already the most stable transcripts in wild-type, so ratios and differences relative to wild-type for these genes are dominated by the wild-type values. We therefore do not conclude that these mRNAs are decapped before deadenylation in *not5*Δ. One other possibility is that decay from steady state in *not5*Δ yeast cannot capture the full spectrum of effects deadenylation has on mRNA decay because the starting tail lengths in *not5*Δ begin at shorter lengths relative to wild-type. Contradictory to this claim, however, is that when we look at transcripts with similar starting tail lengths, we still see slower poly(A) tail removal in *not5*Δ relative to wild-type. Furthermore, we observed a greater shift toward shorter poly(A) tail lengths over time in wild-type yeast than in *not5*Δ yeast, suggesting that deadenylation is greatly impaired at some step in the decay process. The ability of nanopore sequencing to capture poly(A) tail shortening in wild-type yeast suggests that the observed impairment in *not5*Δ is not simply a technical limitation of the sequencing approach. An additional limitation is that assays measuring decay from steady state cannot readily distinguish between slowed proximal deadenylation and slowed decapping, as slow decapping will likely lead to the accumulation of transcripts with short tails, thus altering the poly(A) tail distribution. However, one would expect the poly(A) tail length profiles for proximal deadenylation to be similar to *ccr4*Δ and *caf1*Δ distributions given their role in this step of deadenylation (Albrecht et al., 2025; Schäfer et al., 2014; Webster et al., 2018). It is important to note that the poly(A) tail distribution in any nanopore sequencing sample we presented is a result of the most rate-limiting step in mRNA decay for that sample. Collectively, our findings suggest that the loss of Not5p disrupts global deadenylation dynamics, resulting in the accumulation of short-tailed mRNA species that represent stalled intermediates in the mRNA decay pathway.

We utilized reporters to directly test the effects of Not5p on codon optimality-mediated mRNA decay. The loss of Not5p resulted in stabilization of our non-optimal reporter and destabilization of our optimal reporter. The deadenylation rates for the non-optimal reporter in *not5*Δ yeast were slower, consistent with an increase in mRNA half-life, whereas we saw the mRNA half-life of the optimal reporter decrease and the deadenylation rate increase in *not5*Δ relative to wild-type. While the non-optimal reporter was consistent with the trend we saw in our transcriptome-wide sequencing data, the optimal reporter appeared to deadenylate faster via northern blot analysis, whereas globally we saw little change, or a slowing of deadenylation in our nanopore sequencing. We believe that a limitation of our northern blot analysis is that you cannot differentiate between deadenylation and decapping alone, however, to avoid this complication, we performed poly(A) tail length calculations within an early window of decay. Despite this effort, we believe the faster decay of the optimal reporter in *not5*Δ yeast affected the deadenylation rate measurements, and that nanopore sequencing more accurately captures and differentiates between the presence of poly(A) tails on a transcript. Not5p lacking the N-terminal domain showed similar changes to reporter half-lives as *not5*Δ yeast, albeit to a lesser extent. Despite this, the *not5-NTD*Δ strain showed little to no effect on the deadenylation rate of the non-optimal reporter, and a slight increase in deadenylation rate of the optimal reporter, as assayed by polyacrylamide northern blot analysis. This suggests that alteration of mRNA decay of the non-optimal reporter in this strain is not due to changes in deadenylation rate. In line with this observation, we saw no changes in average poly(A) tail length per gene at steady-state in *not5-NTD*Δ yeast. Although a single reporter cannot establish the global impact of the loss of the Not5p N-terminal domain on mRNA decay, if this effect is representative of a broader trend, it does not manifest as the same codon optimality-dependent alterations in steady-state mRNA levels seen in *not5*Δ yeast, suggesting that either loss of the N-terminal domain alone is not sufficient to alter global codon optimality-mediated mRNA decay, or some other factor may be rescuing the steady state levels of mRNA in this strain.

Polysome profiling analysis showed that wild-type level polysome association of Not1p, Caf1p, and Ccr4p was reduced in *not5*Δ as well as *not5-NTD*Δ yeast, highlighting the importance of this domain in Ccr4-Not complex co-sedimentation to polysomes. However, we noticed several differences between *not5*Δ and *not5-NTD*Δ results that could explain the discrepancies between these mutants at the level of mRNA decay. First, the levels of several factors, Ccr4p, Not1p, Not2-4p were all downregulated upon the loss of Not5p, consistent with previous literature (Collart & Panasenko, 2017; Pillet et al., 2022; Russell et al., 2002; Suzuki et al., 2015). The protein levels of all these factors were rescued in *not5-NTD*Δ yeast, consistent with literature on the homologous CNOT3-N-terminal domain (Suzuki et al., 2015). Thus, the shift into the free fraction for several Ccr4-Not complex factors could be attributed specifically to the N-terminal domain of Not5p, rather than potential pleiotropic downregulation of the Ccr4-Not complex. Furthermore, Not1p appeared to remain slightly associated with polysomes despite the loss of Not5p, which could mean that Not1p is less affected by the loss of Not5p than other Ccr4-Not factors or maintains other contacts with RNA or ribosomes. Ccr4p was shifted to a lower molecular weight band in *not5*Δ that was rescued to the full-length size in *not5-NTD*Δ yeast. All these observations appear to correlate with the partial rescue of mRNA decay phenotypes in *not5-NTD*Δ relative to *not5*Δ yeast. Surprisingly, loss of wild-type polysome association of Caf1p and Ccr4p in *not5-NTD*Δ yeast had no effect on poly(A) tail lengths at steady state. This suggests that the Not5p-N-terminal domain is important for promoting co-sedimentation of the major deadenylases with polysomes under the conditions with which we lysed and ran sucrose gradients. One limitation of this assay is that we are capturing a snapshot of polysomes in time, potentially altered by the use of translation inhibiting drugs, in this case cycloheximide, in our lysis and gradient buffers. Thus, one explanation for the disconnect between Caf1p and Ccr4p reduced polysome co-sedimentation without resulting in robust poly(A) tail length alteration, could simply be due to the way we performed this assay. Alternatively, these enzymes as well as Not1p are still able to function enough to regulate mRNA decay despite this weakened interaction with polysomes upon the loss of the Not5p N-terminal domain.

From a decapping standpoint, we also looked at polysome association of Pat1p and saw that wild-type polysome association of Pat1p was lost in *not5*Δ yeast, but free 80S association was maintained, suggesting this decapping factor can associate to free 80S independent of Not5p. Expression of Not5p-NTDΔ restored polysome co-sedimentation of Pat1p, suggesting that the N-terminal domain of Not5p is dispensable for this association. This implies that the structural integrity of the Ccr4-Not complex is important for the proper association of several mRNA decay factors with translating mRNAs. Importantly, rescue of Pat1p polysome association correlated with a rescue in steady state mRNA levels and poly(A) tail lengths in the *not5-NTD*Δ yeast.

The translational status of mRNA can greatly alter its decay rate. In *not5*Δ yeast, polysome profiles showed a distinct and reproducible decrease in the 80S peak, and subsequent increase in 40S and 60S peaks, indicative of an 80S formation defect. Once again, expression of Not5p lacking the N-terminal domain was sufficient to rescue this polysome profile phenotype. Thus, any effect Not5p has on mRNA decay is greatly entangled in pleiotropic effects on several mRNA decay factors and on normal translational status. Indeed, previous ribosome profiling studies have shown that loss of either Not5p or Not4p results in an accumulation of ribosome footprints at the start codon in metagene analysis plots, suggestive of a defect in translation initiation (Allen et al., 2021). This suggests that the role of Not5p in regulating codon optimality-mediated mRNA decay, and more specifically, the role of the Not5p N-terminal domain in regulating mRNA decay, is more enigmatic than recent literature suggests. These observations reinforce the notion that translation and mRNA decay are not independent processes but are intimately linked.

Taken together, loss of Not5p drastically alters global deadenylation rates and removes most of the codon optimality-dependence of mRNA decay seen in wild-type, at least under the 37°C transcription shutoff conditions used here. Loss of Not5p also results in the persistence of short-tailed mRNA species at steady state, likely due to dysregulated communication with the decapping machinery. Previous studies have established an integral role for Not5p in maintaining the integrity of the Ccr4-Not complex, and our findings suggest that many of the mRNA decay phenotypes associated with the loss of Not5p may arise from pleiotropic effects of the reduced abundance of several other Ccr4-Not factors. The N-terminal domain of Not5p/CNOT3 has been shown to directly interact with ribosomes in three independent cryo-EM studies (Absmeier et al., 2023; Buschauer et al., 2020; Zhu et al., 2024). However, here we demonstrate that deletion of the N-terminal domain produces distinct phenotypes relative to the complete loss of Not5p, suggesting that the established ribosome-binding function of Not5p cannot fully account for its role in global mRNA metabolism. Future studies specifically perturbing the ribosome-binding domain of Not5p/CNOT3, rather than depleting the entire protein, will be important for distinguishing its ribosome-associated functions from its broader roles within the Ccr4-Not complex.

## Supplementary Figure Legends

**Supp. Figure 1. Correlation of changes in mRNA levels with AvgCSC in mRNA decay mutants**

**A.** Log2 (Fold Change in mRNA levels) for *not5Δ, not5-NTDΔ, caf1Δ, ccr4*Δ, and *dcp2*Δ relative to wild-type correlated with AvgCSC per transcript (Spearman correlation). N = number of genes per genotype.

**Supp. Figure 2. Transcriptome-wide mRNA decay in wild-type, *rpb1-1* yeast**

**A.** Heatmap of timepoint 0 normalized mRNA counts over the course of the transcription shutoff per replicate in wild-type, *rpb1-1* yeast. **B.** Residuals per timepoints for the exponential decay curve fitting per gene using least absolute difference (LAD) function for the wild-type shutoff data.

**Supp. Figure 3. Transcriptome-wide mRNA half-life and Average CSC quality control**

**A.** Correlation of this publication’s Nanopore data-derived Average CSC per gene with the calculation from Presnyak et al. 2015 (Spearman rho = 0.965, p < 2e-16, N = 5145). AvgCSC values per gene from Presnyak et al. 2015 were used for all other figures in this study **B.** Correlation plot of this publication’s global mRNA half-lives using Nanopore shutoff in *rpb1-1* yeast with several other publicly available mRNA decay datasets in yeast (Alalam et al., 2022; Czarnocka-Cieciura et al., 2024; Neymotin et al., 2014; Presnyak et al., 2015). **C.** Calculation of CSC per codon using this publication’s data. Codon optimality per codon was defined by cTE as in (Pechmann & Frydman, 2013; Presnyak et al., 2015).

**Supp. Figure 4. Transcriptome-wide mRNA decay in *not5*Δ, *rpb1-1* yeast**

**A.** Heatmap of timepoint 0 normalized mRNA counts over the course of the transcription shutoff per replicate in *not5Δ, rpb1-1* yeast. **B.** Residuals per timepoints for the exponential decay curve fitting per gene using least absolute difference (LAD) function for the *not5*Δ shutoff data.

**Supp. Figure 5. Transcriptome-wide poly(A) tail shortening in wild-type yeast**

**A.** Heatmap of median Poly-A tail lengths per gene normalized to timepoint 0 over the course of the transcription shutoff in triplicate for wild-type yeast. **B.** Quantile poly(A) tail lengths averages across the transcriptome in wild-type yeast over the course of the transcription shutoff. **C.** Distribution of median poly(A) tail length per gene averaged per timepoint across the entire transcriptome over the course of the transcription shutoff in wild-type yeast. **D.** Median poly(A) tail length per gene averaged into 5 equal bins by AvgCSC across the entire transcriptome over the course of the transcription shutoff in wild-type yeast, colored by AvgCSC bins. **E.** Residuals from the fits of the poly(A) tail length per gene per timepoint in triplicate for wild-type yeast. Median poly(A) tail length per gene per replicate was individually fit to a single exponential decay equation using least absolute difference (LAD) to calculate deadenylation rates per gene. Data excluded the 30-minute timepoint to match *not5*Δ dataset as a control.

**Supp. Figure 6. Transcriptome-wide poly(A) tail shortening in *not5*Δ yeast**

**A.** Heatmap of median Poly-A tail lengths per gene normalized to timepoint 0 over the course of the transcription shutoff in triplicate for *not5*Δ yeast. **B.** Quantile poly(A) tail lengths averages across the transcriptome in *not5*Δ yeast over the course of the transcription shutoff. **C.** Distribution of median poly(A) tail length per gene averaged per timepoint across the entire transcriptome over the course of the transcription shutoff in *not5*Δ yeast. **D.** Median poly(A) tail length per gene averaged into 5 equal bins by AvgCSC across the entire transcriptome over the course of the transcription shutoff in *not5*Δ yeast, colored by AvgCSC bins. **E.** Residuals from the fits of the poly(A) tail length per gene per timepoint in triplicate for *not5*Δ yeast. Median poly(A) tail length per gene per replicate was individually fit to a single exponential decay equation using least absolute difference (LAD) to calculate deadenylation rates per gene. Data excluded the 30-minute timepoint because of obvious global increase in mRNA counts in *not5*Δ mRNA count data at this timepoint despite SIRV spike-in RNA normalization.

**Supp. Figure 7. Global transcription shutoff and relationship between mRNA decay and AvgCSC**

**A.** Wild-type mRNA half-lives per gene showed a negative correlation overall with median deadenylation rate per gene (Spearman rho = −0.682, p < 2e-16), N = 4,017). Genes colored by AvgCSC. **B.** *not5*Δ mRNA half-lives per gene showed a negative correlation overall with median deadenylation rate per gene (Spearman rho = −0.281, p < 2e-16), N = 3,571). Genes colored by AvgCSC. **C.** Polyacrylamide northern blot analysis of biological replicate #2 RNA submitted for Nanopore sequencing, probed for endogenous RPL41A transcript.

**Supp. Figure 8. Polyacrylamide northern blot replicates for SYN optimality reporters with deadenylation rates**

**A.** Biological replicates for SYN-OPT and SYN-NON-OPT Gal/UAS induced transcription, followed by glucose repression over time in wild-type, *not5*Δ, and *not5-NTD*Δ yeast. **B.** Quantification and curve fitting to exponential decay equation for poly(A) tail lengths of SYN optimality reporters in wild-type, *not5*Δ, and *not5-NTD*Δ samples. **C.** mean mRNA half-lives for the SYN-OPT and NON-OPT reporters in wild-type. In wild-type cells, the mean SYN-NON-OPT mRNA half-life was significantly shorter than that of SYN-OPT, decreasing from 14.83 min to 3.53 min (76.2% reduction, p = 0.0212). Statistical significance was assessed using a two-tailed paired t-test, with experimental batches treated as matched replicates (n = 3). **D.** Mean deadenylation rate constants for the SYN-OPT and NON-OPT reporters in wild-type. In wild-type cells, the mean SYN-NON-OPT apparent deadenylation rate constant was significantly higher than that of SYN-OPT, increasing from 0.0133 min⁻¹ to 0.1467 min⁻¹ (1000% increase, p = 0.0117). Statistical significance was assessed using a two-tailed paired t-test, with experimental batches treated as matched replicates (n = 3).

**Supp. Figure 9. Polysome profiling and western blot analysis of Ccr4-Not factors**

**A.** Not1-HA polysome profiling replicates. **B.** Ccr4-HA polysome profiling replicates. **C.** Caf1-HA polysome profiling replicates. Replicates 2-3 were 16 fractions instead of 10. Fractions were grouped into the 10-fraction quantification as follows: 1,2,3 = 1&2; 4,5 = 3; 6 = 4; 7 = 5; 8,9 = 6; 10,11 = 7; 12, 13 = 8; 14,15 = 9; 16 = 10. **D.** Representative polysome profiling traces from the Ccr4-HA replicates for wild-type (black), *not5*Δ (blue), and *not5-NTD*Δ (orange) samples. Legend: IN = Input sample from total lysate, M = Marker protein ladder, Free = Free Fractions, Dil. ¼ = Free fraction was diluted to 1:4 that of the remaining fractions.

**Supp. Figure 10. Polysome profiling and whole cell lysate western blots for Ccr4-Not complex factors**

**A.** Polysome profiling western blot of Not5-HA in wild-type and *not5-NTD*Δ yeast. **B.** Polysome profiling of Pat1-HA in wild-type, *not5*Δ, and *not5-NTD*Δ yeast. **C.** Whole cell lysate western blot analysis of Ccr4-Not complex factors and decapping factors in wild-type, *not5*Δ, and *not5-NTD*Δ yeast. Samples are normalized to total RNA levels as in polysome profiles using the Qubit XR RNA assay kit. *not5*Δ yeast have a well-characterized protein defect such that Ponceau and loading controls always appear down when normalizing to total protein.

## Materials and Methods

### Polysome profiling

Yeast pellets were lysed in 400 µL lysis buffer (1 µL 100 mg/mL cycloheximide, 100 µL 10X lysis buffer, 100 µL 10% triton-X, 2 µL 0.5 M DTT, fill to 1 mL with water). 10X lysis buffer: (final concentration of 200mM HEPES pH 7.4, 1M KOAc, and 100 mM MgOAc2). Samples were lysed with glass bead mixing and vortexing at 4°C. Cell lysates were separated from glass beads via centrifugation and puncturing tube with needle. Lysates were then cleared by centrifugation for 10 min at 15,000 RPM at 4°C. Cleared lysates were then quantified using Qubit XR RNA quantification kit to measure total RNA.

Lysates containing 500 μg of total RNA were run through 10%–45% sucrose gradients using Beckman Coulter SW41 Ti rotor at 41,000 rpm for 4°C for 1:45 hr. Gradients were fractionated using BioComp fractionator, into 10 or 16 fractions, as well as the Dead volume labeled D in polysome western blots. Fractions were precipitated in a final concentration of 10% TCA.

### Western blot analysis

TCA precipitated samples were spun at 4°C to pellet protein. Pellets were washed with 80% acetone and dried. Samples were then resuspended directly in 1X SDS loading dye (BioRad), boiled at 95°C for 5 min and vortexed. Free fractions were diluted to 1:4 or 1:8 the ratio of the remaining samples using 1X SDS and water to fully dissolve pellets. Tris-HCl pH 8.0 was added as needed, 5M urea was added as needed to fully dissolve samples. Boiled and dissolved protein samples were then run on 4-15% Tris-Glycine precast midi-gels (BioRad) for 30 minutes at 200V. Gels were transferred to 0.45 µm PVDF membrane via wet transfer using 1X transfer buffer (BioRad) for 1 hour at 100V at 4°C. Membranes were blocked with 5% milk in 1X-TBS for 1 hour at room temperature. Blots were probed with primary antibody overnight at 4°C, washed with 1X TBS-Tw (0.01%) 3X for 5 min each at RT. Blots were then probed with secondary antibody for 2 hours at RT. Blots were then imaged using an Amersham Typhoon biomolecular imager.

### Northern blot analysis

Yeast pellets were lysed via glass bead vortexing followed by phenol-chloroform extraction. 15 µg total RNA per sample was loaded into 6% Urea-PAGE gels and run for 16 h at 400V in 1X TBE. Gels were transferred in 0.5X TBE at 50V for 3 hrs.

Membranes were UV-crosslinked, then washed and probed with gamma-ATP radiolabeled DNA oligos that hybridize to the 3’UTR of the target RNA. Membranes were exposed and imaged via the Amersham Typhoon Phos-Imager.

#### Collection of Transcription shutoff samples

Yeast transformed with Gal-promoter synthetic ORF codon optimality reporters were grown in SG -dropout media from 0.1-0.4 OD600 at 24°C. Samples were spun down, washed with 20mL no sugar media, then 2 mL were collected for timepoint 0, the remainder was added to 2 mL 40% glucose to shutoff the Gal-promoter. Timepoints were collected in 2 mL aliquots from 2-60 min

#### Calculation of deadenylation rate

10-pixel width columns were used to measure pixel migration distance per lane in each northern blot using ImageQuant imaging software. Distributions of pixel migration distance per lane were exported as .txt files and imported into RStudio. Here, the median of each pixel distribution was calculated per lane and subtracted from the median of the oligo-dT/RNaseH digested control distance travelled, creating a representative tail length value per lane. Tail length values at timepoint 0 were normalized to 100%, timepoints were then calculated as percent tail remaining. Tail measurements were fit to a single exponential decay curve using the nonlinear least squares (nls) function in RStudio to calculate deadenylation rates. Late timepoints were excluded to calculate deadenylation within the window of mRNA decay. Statistical comparisons of mRNA half-lives and Deadenylation rates between genotypes was done using PRISM 11.

### Nanopore cDNA-PCR RNA sequencing

#### Steady state total RNA

Yeast were grown in SD – complete, or SD – URA media (depending on genotype) at 24°C from 0.1-0.4 OD600. Samples were pelleted and frozen at -80°C until lysed. Glass bead phenol chloroform RNA isolation was performed on samples (*see northern blot analysis methods).* RNA integrity was checked on agarose gel, nanodrop, as well as tape station (RIN >7). Qubit BR RNA kit was used to measure total input RNA. 1,500 ng of total RNA per sample was taken through the cDNA-PCR Barcoding Kit 24 V14 (SQK-PCB114.24) RNA-sequencing Nanopore protocol. cDNA was amplified with 14 cycles.

Samples were checked for size and amplification using tape station. Samples were pooled and the total library was split onto two PromethION flow cells, run at the same time for 72 hours. Samples were base-called in real-time via the MinKNOW software and poly(A) tails were called and added to output files as pt-tags using Dorado.

#### Steady state -Data analysis

Unaligned tail-called BAM files were mapped and counted using Isoquant. Read ids and pt tags were extracted from tail called bam files. Isoquant read assignment files were merged with extracted with read ids and pt tag files. This gives an output file of read ids, transcript ids, gene id and pt values. Output was used to calculate mean, median, mode, and standard deviation (std) of tail length per gene id. This was merged with count per gene data from the Isoquant count output file. Count/tail data was analyzed further in RStudio; tail lengths were filtered across replicates by removing genes with fewer than 20 counts summed across all replicates and removed if containing fewer than two replicates worth of data. Counts were analyzed using DEseq2 for all log2(foldchange) plots in the paper. Tail median per gene were averaged across replicates for all figures in the paper.

#### Transcription shutoff rpb1-1 total RNA over time

Yeast were grown at 24°C in same conditions as was done for steady-state nanopore methods (see *Steady state total RNA*). Rpb1-1 yeast were switched from 24° to the non-permissive temperature at 37°C after taking a timepoint 0 sample. Samples from 4, 8, 15, and 30 min were then collected at 37°C over the course of the transcription shutoff. All downstream steps were the same as was done for the steady-state nanopore analysis (see *Steady state total RNA*).

#### Transcription shutoff rpb1-1 – Data analysis

Unaligned tail-called BAM files were mapped using minimap2 and counted using featureCounts -L for long-read mode. FeatureCounts count files were then processed exactly as was done for steady-state nanopore analysis, except using the featureCounts read assignment files which can be output with -R CORE.

#### Calculation of mRNA half-lives globally

For mRNA half-lives globally, per gene count files were read into RStudio and timepoint 0 samples were filtered to remove genes with fewer than 10 Spike-In normalized counts. Then counts were normalized to timepoint 0 and decay from 100% was assessed for all genes. Data were then filtered such that decay trajectories per gene were consecutive timepoints only. Then data was fit to exponential decay curves using the RStudio quantreg:nlrq function with tau = 0.5 for a standard LAD (least absolute difference) non-linear regression curve fitting. Curve fitting was assessed for residuals and mean absolute error of residuals (MAE) was used to filter poor fits by keeping only fits below MAE of 30. Any fits that got negative decay rate (k) values were filtered out. Analysis and data visualization was performed in RStudio.

#### Calculation of deadenylation rate globally

For global deadenylation rate calculations, featureCounts output files with gene_id was joined using the unaligned BAM files with pt tag per read to create a master dataframe of gene_id per read with pt tag per read. Median, mean, standard deviation and quantiles of tail lengths were measured from this data frame, and the median tail measurement was bootstrapped with a custom python script using the scipy.stats.bootstrap. This generated median tail length with 95% Confidence intervals (CI-95%). Final tail length per read data frames were read into RStudio for further analysis. Data were filtered more stringently with read cutoff of fewer than 20 reads. Furthermore, gene trajectories were filtered for consecutive timepoints, trajectories were kept only if present at timepoint 0 and then filtered for CI width of 20 or less globally.

This allowed for more stringent tail median lengths per gene per timepoint. Following this, tail median lengths were fit to exponential decay curves using LAD, just as was done for mRNA half-lives using the quantreg:nlrq function tau = 0.5. Output fits were inspected for residuals and MAE. Samples were then averaged across replicates, keeping only rates per gene that had 2 or more replicates worth of tail trajectory data following filtering. Analysis and data visualization was performed in RStudio.

## Data Availability

All data used in this manuscript are available in the Gene Expression Omnibus, and can be accessed with accession number GSE352958.

## Acknowledgements

We thank the Timp lab at Johns Hopkins University for their support, use of their PromethION, and help acquiring data for the nanopore sequencing analysis.

## Declaration of AI technologies

Artificial intelligence was used to help write and debug code for analysis and edit writing of the manuscript.

## Author contributions

L.N.C. Conceptualization, methodology, validation, formal analysis, investigation, data curation, writing, review and editing, visualization

S.M. Supervision, data curation, validation, review and editing, project administration

H.E. Data curation, methodology, resources

A.S Investigation, validation, review and editing

W.T. Resources, methodology, project administration, funding acquisition

J.C. Conceptualization, methodology, supervision, review and editing, project administration, funding acquisition, resources

## Funding

This research was supported by the National Institutes of Health, National Institute of General Medical Sciences F31GM151817-02 (L.N.C). The National Institutes of Health: R35GM144114 (J.C.).

## Declaration of interests

The authors declare no competing interests

## Notes

### Competing Interest Statement

The authors have declared no competing interest.

